# EGF-family proteins promote *Borrelia burgdorferi* chemotaxis and are exploitable therapeutic targets

**DOI:** 10.64898/2026.12.07.772002

**Authors:** M.K. Nima, S. Hu, K. Noor, J. Malogan, E.E. Johnson, E. Fikrig, T.J. O’Connor, A.J. O’Neal, T.M. Hart

## Abstract

Host-pathogen protein-protein interactions are critical to the ability of the Lyme disease pathogen, *Borrelia burgdorferi*, to colonize host tissues, evade host immune defenses, and generally survive within the vertebrate host. The characterization of these interactions is therefore important not only for identifying targets for improved therapeutics and preventatives for Lyme disease, but also for uncovering the basic biological mechanisms by which these bacteria interact with their host environment. We previously identified epidermal growth factor (EGF) as a human protein that binds *B. burgdorferi* and induces the expression of spirochete genes associated with mammalian infection. Here, we characterize *B. burgdorferi* interactions with EGF and another EGF-like domain-containing protein, betacellulin (BTC), and examine their therapeutic tractability. Using flow cytometry and microscopy, we demonstrate that both EGF and BTC bind intact spirochetes, and that these proteins recognize overlapping, protease-sensitive binding sites on the spirochete surface. Both proteins preferentially bind the spirochete poles, where proteins involved in chemotaxis are known to localize, and indeed, chemotaxis assays demonstrate that both EGF and BTC act as potent chemoattractants for *B. burgdorferi*. Further, we demonstrate that these interactions can be exploited to promote immune-mediated clearance of the spirochetes, with Fc chimeras of EGF and BTC promoting complement-mediated killing and enhancing opsonophagocytosis by human and murine macrophages. Together, these findings suggest that EGF-family proteins represent a class of host-derived environmental stimuli recognized by *B. burgdorferi*, and that these interactions are therapeutically vulnerable. Characterization of these interactions may reveal previously unrecognized mechanisms by which *B. burgdorferi* senses and responds to the mammalian host environment, while identifying new vulnerabilities that can be exploited for the development of therapeutics and preventatives for Lyme disease.

## INTRODUCTION

Lyme disease is the most common vector-borne disease in the United States, where an estimated 476,000 people are diagnosed and treated annually. Caused by the spirochete bacteria, *Borrelia burgdorferi* sensu lato, and transmitted through the bite of infected *Ixodes* ticks, the infection can disseminate from the skin at the tick bite site to distal tissues, causing dermatologic, musculoskeletal, cardiac, and neurological disease [1, 2]. Although antibiotic treatment is effective for most patients, particularly when treated early, the burden of Lyme disease and the potential for post-infectious disease support the continued investigation of additional approaches to prevention and treatment [1, 2]. During the disease cycle between the tick vector and vertebrate host, *B. burgdorferi* must interact with host and vector proteins to adapt to changing environmental conditions, evade host immune defenses, and colonize host tissues [3]. Sensing the host environment and coordinating the expression of factors involved in these interactions enable the spirochetes to infect the host and cause disease [4]. Therefore, a better understanding of these interactions and their coordination can reveal improved targets for therapeutics or preventatives to block *Borrelia* infection and prevent Lyme disease.

Interactions with human proteins are essential for microbial pathogenesis, enabling pathogens to colonize tissues and evade host immune defenses [5]. This is especially true for *B. burgdorferi*, which encodes over 100 outer surface proteins, many of which bind human proteins to facilitate successful infection [1, 3]. As *B. burgdorferi* disseminates to colonize distal tissues, adhesins such as DbpA/B mediate attachment to host extracellular matrix components [3, 6, 7]. Variation in DbpA alone contributes to spirochete tissue tropism, with different DbpA variants supporting colonization of mammalian hearts, joints, and skin [8]. The spirochetes must also evade host immune defenses, including complement [3, 9]. Towards this, other *B. burgdorferi* lipoproteins, like CspA and CspZ, recruit host complement inhibitors like factor H, locally inhibiting complement activation and protecting the spirochetes from complement-mediated killing, and are similarly important for infection [10].

*B. burgdorferi* must also interact with host factors to direct motility and chemotaxis through the host [11, 12] and coordinate the expression of virulence factors throughout the disease cycle [4, 13]. For example, mammalian host-associated molecules, including N-acetylglucosamine, glucosamine, and glutamate, as well as the tick salivary protein Salp12, have been identified as chemoattractants for *B. burgdorferi* [14, 15]. Although *B. burgdorferi* encodes several surface proteins that are hypothesized to recognize chemoattractants, actual mechanisms of recognition and specific receptor-stimuli pairings remain unknown. Beyond directing motility, *B. burgdorferi* must coordinate the expression of virulence factors in response to environmental cues encountered throughout the disease cycle. This is well illustrated by the changing expression of two prominent surface proteins, OspC and VlsE [16–19]. OspC facilitates early host colonization through adhesion and complement evasion [20, 21]. However, it elicits a borreliacidal antibody response, requiring *B. burgdorferi* to repress OspC as the adaptive immune response develops to avoid killing mediated by anti-OspC antibodies [22, 23]. As OspC expression is reduced, *B. burgdorferi* induces expression of another surface protein, VlsE, which enables immune evasion through antigenic variation, supporting spirochete survival during later stages of infection [24–27]. Other virulence factors also undergo differential regulation; for example, CspA is downregulated while CspZ is upregulated during tick-to-host transmission [10]. However, the environmental stimuli recognized to coordinate such changes in gene expression, and the *B. burgdorferi* proteins responsible for receiving them, remain largely unknown [4]. Understanding these interactions could provide further insight into how the spirochetes establish and maintain infection, and identify valuable targets for therapeutics and preventatives.

To identify host factors recognized by *B. burgdorferi*, we previously probed a yeast display library of over 3,000 human extracellular proteins with whole *B. burgdorferi* to identify those enriched by spirochete treatment. In doing so, we identified an interaction with epidermal growth factor (EGF), which we confirmed by flow cytometry [28]. EGF is one member of a family of host growth factors that regulate cellular proliferation and tissue homeostasis [29, 30]. Proteins of this family share an EGF-like domain and activate members of the EGF receptor family, although individual ligands differ in receptor interactions, expression patterns, and biological activity. EGF itself is especially enriched in kidney and pancreas, though is present in several tissues [31, 32]. Interactions with EGF-family ligands have been described with other pathogens, though the outcome of the interaction varies. Both *Mycobacterium avium* and *M. tuberculosis* bind EGF, and EGF exposure was reported to enhance bacterial growth in culture and in macrophages [33]. *Schistosoma mansoni* expresses an EGF-receptor homolog that recognizes human EGF, stimulating protein and DNA synthesis in the parasite [34]. The membrane-anchored heparin-binding EGF-like growth factor serves as the cellular receptor of diphtheria toxin [35, 36].

Our previous findings indicated that treatment of *B. burgdorferi* with EGF induces the expression of spirochete genes associated with vertebrate infection [28], raising the possibility that *B. burgdorferi* recognizes EGF as an environmental cue to coordinate expression of virulence factors, or otherwise influence spirochete behavior within the host. However, the EGF-*B. burgdorferi* interaction remains poorly characterized, and the picture is further complicated by the identification of a second *B. burgdorferi*-enriched EGF-like domain-containing protein in our screens, betacellulin (BTC), though this interaction was not validated [28]. BTC is secreted into the blood and is expressed by skin keratinocytes [31, 32], suggesting it is available to the infecting spirochetes both at the tick bite site during transmission and during hematogenous dissemination in the host. The identification of this second EGF-like domain-containing protein raises questions about the specificity of EGF recognition and warrants further characterization. As EGF-like domain-containing proteins are a new class of proteins recognized by *B. burgdorferi*, more detailed functional and mechanistic studies are warranted. It is unclear how EGF and BTC bind the surface of the spirochetes, if they bind via similar mechanisms, or if these interactions even matter for infection and disease. Resolving these questions are essential for identifying the bacterial receptors and investigating the biological significance of growth-factor recognition.

Mechanisms of interactions with host proteins make promising targets for Lyme disease preventatives. For example, a vaccine targeting CspZ designed to block Factor H (FH) binding protects against infection in mice [37, 38]. These interactions can also be targeted for therapeutics. For example, fusing FH to an immunoglobulin Fc domain can opsonize the pathogens and promote complement-mediated killing and engagement of Fcγ receptors on phagocytes. In *Staphylococcus aureus*, these FH-Fc constructs enhance complement deposition, and promote phagocyte-mediated killing [39]. In Lyme *Borrelia*, FH-Fc similarly promotes complement-dependent killing *in vitro* and reduces bacterial colonization and joint inflammation in mice when administered pre-exposure [40]. Whether other host-derived proteins, such as EGF and BTC, can similarly serve to mark the spirochetes for immune-mediated clearance remains unknown.

Here, we characterized the *B. burgdorferi* interactions with EGF and BTC, and examined their potential to be targeted to kill the spirochetes. BTC binding was independently validated, and reciprocal competition between EGF and BTC suggests they bind through overlapping binding sites. Binding of both ligands was sensitive to proteinase K treatment, indicative of a surface protein, and was preferentially localized to the spirochete poles. Chemotaxis assays indicated that both EGF and BTC act as chemoattractants for *B. burgdorferi*, supporting their shared roles as environmental stimuli recognized by the spirochetes, and providing more detailed functional characterization. Finally, Fc-tagged EGF and BTC promoted complement-dependent killing and uptake by both human and murine phagocytes. Together, these findings characterize interactions between EGF-family proteins and *B. burgdorferi* and their potential functional significance, and demonstrate that these interactions can be exploited to promote antimicrobial immune activity *in vitro*, providing a foundation for future investigation of their biological significance and therapeutic potential.

## RESULTS

### EGF and BTC recognize overlapping and protease-sensitive binding sites on the *B. burgdorferi* surface

Our previous screening work demonstrated that EGF binds to *B. burgdorferi* and indicated that another EGF-like domain-containing protein, BTC, bound to the spirochetes as well [28]. To orthogonally validate BTC binding and examine its binding relative to EGF, we treated *B. burgdorferi* B31 with human EGF or BTC, or PBS as a negative control, and examined binding by flow cytometry using rabbit anti-EGF or anti-BTC antibodies followed by a PE-conjugated anti-rabbit antibody. Indeed, we found both EGF- and BTC-treated spirochetes exhibited significantly greater fluorescence than antibody-only PBS-treated spirochetes, confirming that both growth factors bound to *B. burgdorferi* (PBS MFI: 405; EGF: 58,955, *p* = 0.002; BTC: 34,474, *p* = 0.028; Kruskal-Wallis with Dunn’s post hoc; Fig. 1A). There were no significant differences in fluorescence among the EGF- and BTC-treated spirochetes (Kruskal-Wallis with Dunn’s post hoc; *p* > 0.999), indicating both growth factors bound to the spirochetes at similar levels (Fig. 1A).

**Figure 1.**
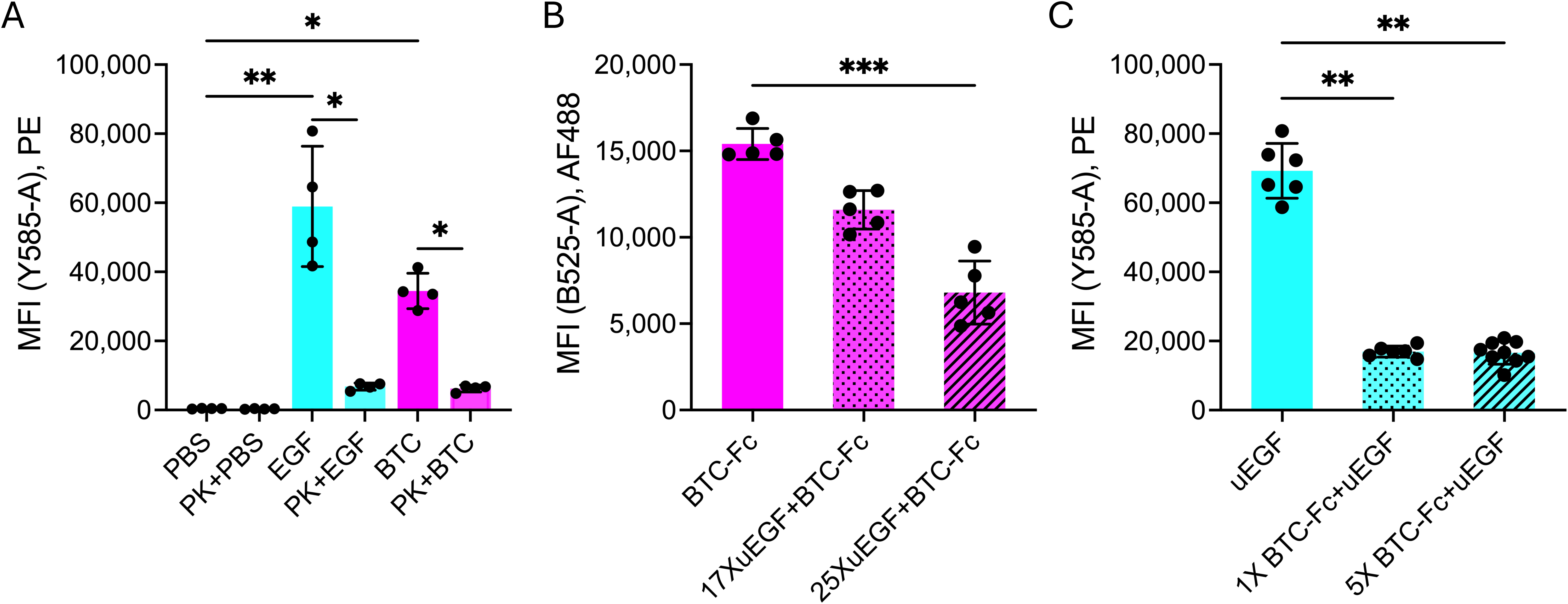
EGF and BTC recognize overlapping, protease-sensitive binding sites on the *B. burgdorferi* surface. (**A**) Flow cytometric analysis of EGF and BTC binding to *B. burgdorferi* B31 pre-treated with or without proteinase K (PK) pretreatment (200 µg/mL, 1 h). Ligand binding was detected using rabbit anti-EGF or anti-BTC antibodies followed by PE-conjugated donkey anti-rabbit IgG. Both EGF and BTC binding resulted in significantly greater fluorescence than antibody-only PBS control (p = 0.002 and p = 0.028, respectively; Kruskal-Wallis test with Dunn’s multiple comparisons test). PK pretreatment significantly reduced EGF and BTC binding (p = 0.0286 for both), but did not affect background fluorescence (p = 0.3429; Mann-Whitney tests; n = 4 per condition). (**B**) BTC-Fc binding to spirochetes preincubated with a 17- or 25-fold excess of untagged EGF (uEGF), detected using an Alexa Fluor 488-conjugated anti-human IgG1 Fc antibody (n = 5 per condition). (**C**) uEGF binding to spirochetes preincubated with 1x or 5x BTC-Fc, detected as in (**A**) (n = 6 per condition, except 5x BTC-Fc ± uEGF, n = 9). Statistical significance in (**B**) and (**C**) was determined using Kruskal-Wallis tests with Dunn’s multiple comparisons tests against the respective no-competitor controls. Bars represent mean ± SD, with individual points representing biological replicates. *p < 0.05, **p < 0.01, ***p < 0.001; all others, not examined or not significant.

We next sought to further characterize the *B. burgdorferi* factor responsible for binding EGF and BTC by determining whether it is surface-accessible and sensitive to protease treatment. We treated whole spirochetes with 0.20 mg/ml proteinase K (PK) for 1 hour, washed, and incubated with EGF, BTC, or PBS as a negative control (Fig. 1A), then assessed binding by flow cytometry as above. PK pretreatment significantly reduced binding of both EGF and BTC compared to untreated spirochetes, with approximately 8.7-fold and 5.5-fold reductions in fluorescence, respectively (PK-EGF MFI: 6,801, *p* = 0.0286; PK-BTC: 6,234, *p* = 0.0286; Mann-Whitney test; Fig. 1A). As expected, PK treatment did not significantly affect the minimal background fluorescence of antibody-only PBS controls (PK-PBS MFI: 336, *p* = 0.3429; Fig. 1A). Together, these results indicate that *B. burgdorferi* binding to EGF and BTC is mediated by protease-sensitive binding sites on the spirochete surface.

As BTC contains an EGF-like domain [30] and both BTC and EGF exhibited similar binding patterns, we hypothesized that these proteins bind to a common site on the *B. burgdorferi* surface. To test this, we performed reciprocal competitive binding assays using flow cytometry. Mid-log-phase *B. burgdorferi* B31 spirochetes were preincubated with a 17- or 25-fold excess of untagged EGF (uEGF) prior to incubation with 1 μg of Fc-tagged BTC (BTC-Fc), followed by an anti-Fc antibody (Fig. 1B). Preincubation with a 17-fold excess of uEGF reduced BTC-Fc binding by approximately 25%, though this was not statistically significant, whereas preincubation with a 25-fold excess of uEGF significantly reduced BTC-Fc binding by approximately 56% (MFI BTC-Fc with no uEGF: 15,406; 17X uEGF: 11,594, *p* = 0.1542; 25X uEGF: 6,798, *p* = 0.0008; Kruskal-Wallis with Dunn’s post hoc; Fig. 1B). These results suggest dose-dependent inhibition of BTC-Fc binding by uEGF.

In the reciprocal experiment, spirochetes were preincubated with a 1- or 5-fold excess of BTC-Fc (due to the differences in protein size) prior to incubation with uEGF, and binding was assessed using a rabbit anti-EGF antibody followed by a PE-conjugated donkey anti-rabbit secondary antibody. Preincubation with either concentration of BTC-Fc significantly reduced uEGF binding by approximately 76% relative to spirochetes incubated with uEGF alone (MFI uEGF with no BTC-Fc: 69,263; 1X BTC-Fc: 16,964, *p* = 0.0078; 5X BTC-Fc: 16,622, *p* = 0.0024; Kruskal-Wallis with Dunn’s post hoc; Fig. 1C), indicating that EGF and BTC likely share overlapping or interdependent binding sites on *B. burgdorferi*.

### EGF and BTC preferentially bind the poles of *B. burgdorferi* and act as spirochete chemoattractants

To further characterize EGF and BTC binding to *B. burgdorferi*, we next examined binding by immunofluorescence widefield microscopy. GFP-expressing *B. burgdorferi* B31 spirochetes were treated with EGF, BTC, or PBS alone, followed by rabbit anti-EGF or anti-BTC antibodies and PE-conjugated anti-rabbit IgG secondary antibodies, as in the flow cytometry experiments above. Spirochetes were then counterstained with Hoechst 33342 and imaged by immunofluorescence microscopy (Fig. 2A).

**Figure 2.**
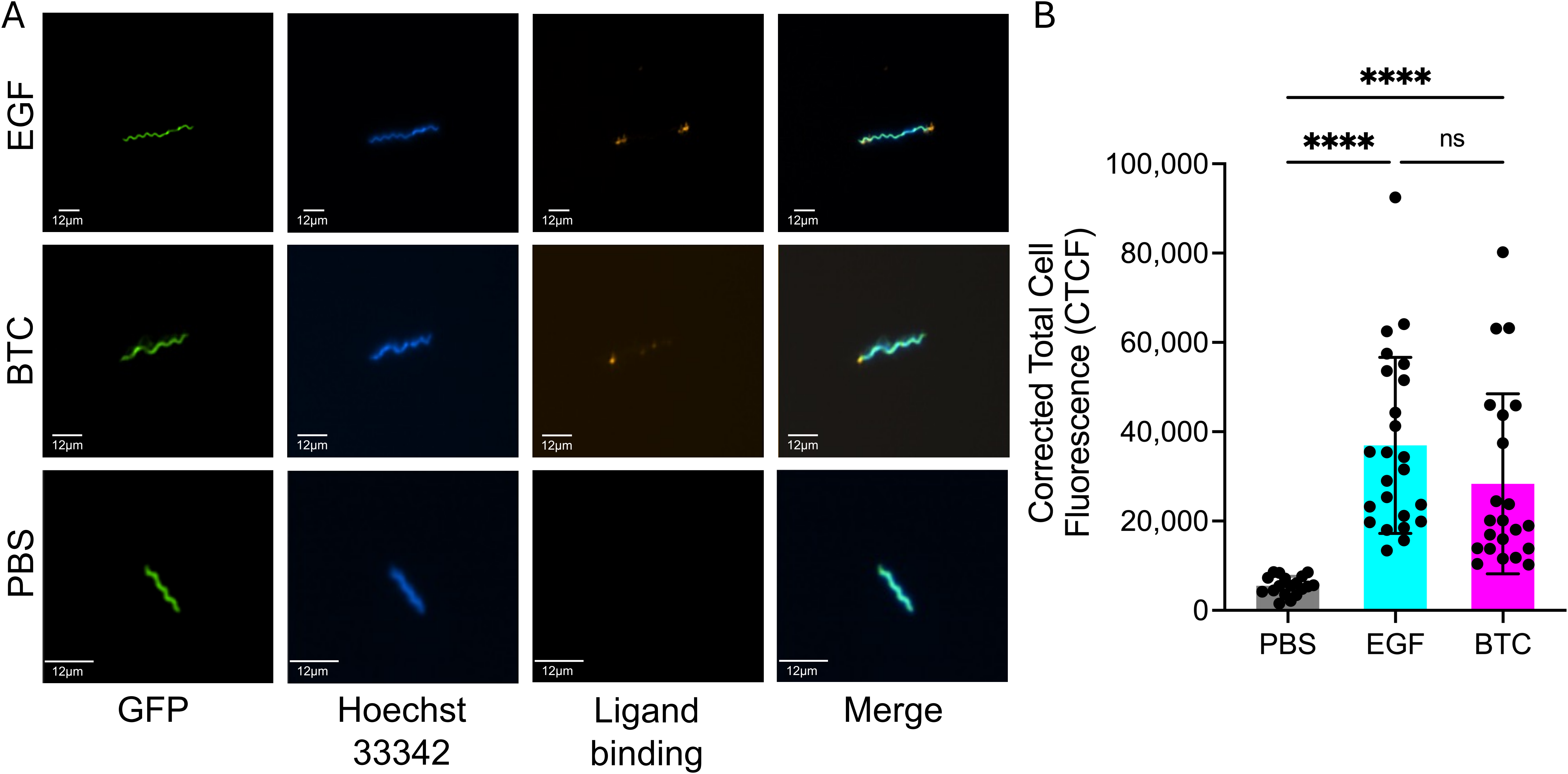
Immunofluorescence microscopy confirms EGF and BTC binding to *B. burgdorferi*. (**A**) Representative fluorescence microscopy images of GFP-expressing *B. burgdorferi* B31 incubated with EGF, BTC, or PBS (antibody-only control). Columns show spirochetes (endogenous GFP, green), DNA (Hoechst 33342, blue), ligand binding (PE, orange), and merged images. Scale bars, 12 µm. (**B**) Quantification of ligand binding by corrected total cell fluorescence (CTCF). EGF and BTC treatment resulted in 6.67- and 5-fold increases in CTCF, respectively, relative to the PBS control (p = 0.0001 for both). Statistical significance was determined using a Kruskal-Wallis test with Dunn’s multiple comparisons test. Bars represent mean ± SD, with individual points representing individual spirochetes (EGF, n = 37; BTC, n = 35; PBS, n = 18). ****p < 0.0001, ns = not significant.

Consistent with our flow cytometry experiments, we observed significant 6.67- and 5-fold increases in corrected total cell fluorescence (CTCF) in EGF- and BTC-treated spirochetes, respectively, compared to PBS-treated spirochetes (EGF Mean CTCF: 36,954, *p* = 0.0001; BTC: 28,352, *p* = 0.0001; Kruskal-Wallis with Dunn’s post hoc; Fig. 2B), further confirming binding of both proteins. CTCF did not differ significantly between EGF- and BTC-treated spirochetes.

To characterize the spatial distribution of ligand binding, individual spirochetes were scored for signal localization at one pole, two poles, the mid-cell region (middle), or a combination of polar and mid-cell positions (pole+ middle) for a total of 36 spirochetes across two biological replicates (n = 15 for EGF, n = 21 for BTC). Both EGF and BTC preferentially localized to the spirochete poles, as demonstrated by line-profile analyses showing fluorescence intensity peaks corresponding to the cell termini (Fig. 3A, B). For both ligands, binding patterns deviated significantly from a uniform distribution (EGF: χ^2^ = 14.60, df = 3, *p* = 0.0022; BTC: χ^2^ = 9.29, df = 3, *p* = 0.0257; Fig. 3C), with the majority of spirochetes displaying signal concentrated at a single pole (EGF: 67%; BTC: 52%; Fig. 3C). Smaller proportions exhibited localization at two poles (EGF: 7%; BTC: 14%; Fig. 3C), the mid-cell region (EGF: 20%; BTC: 10%; Fig. 3C), or combined polar and mid-cell positions (EGF: 7%; BTC: 24%; Fig. 3C). The overall distribution of binding patterns did not differ significantly between EGF and BTC (χ^2^ = 3.00, df = 3, *p* = 0.3920; Fig. 3C).

**Figure 3.**
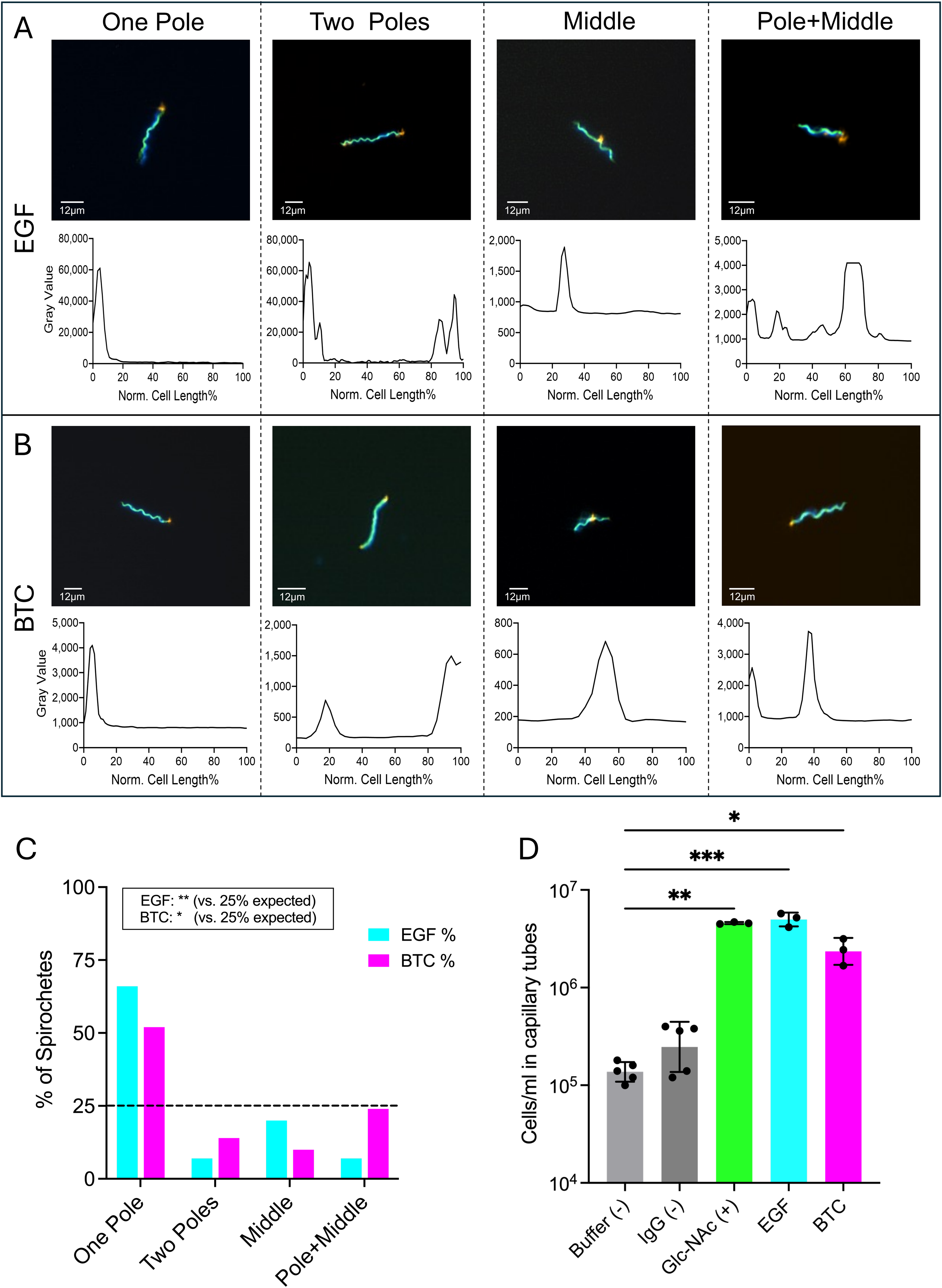
EGF and BTC preferentially bind the poles of *B. burgdorferi* and act as spirochete chemoattractants. (**A, B**) Representative fluorescence microscopy images of EGF (**A**) and BTC (**B**) binding to individual spirochetes, illustrating four spatial binding patterns: one pole, two poles, middle, and pole/s + middle. Fluorescence intensity profiles along the normalized spirochete length are shown below each image. Scale bars, 12 µm. (**C**) Percentage of spirochetes exhibiting each binding pattern following incubation with EGF (n = 15) or BTC (n = 21). The dashed horizontal line indicates the expected frequency under a uniform distribution (25% per category). Binding patterns deviated significantly from a uniform distribution for both EGF (χ^2^ = 14.60, df = 3, p = 0.0022) and BTC (χ^2^ = 9.29, df = 3, p = 0.0257), with 67% and 52% of spirochetes exhibiting single-pole binding, respectively (χ^2^ goodness-of-fit tests). The distributions did not differ significantly between EGF and BTC (χ^2^ = 3.00, df = 3, p = 0.3920; χ^2^ test of independence). (**D**) Spirochete concentrations in capillary tubes containing EGF, BTC, N-acetylglucosamine (GlcNAc; positive control), human IgG, or motility buffer alone (negative control) following a 2-h incubation. EGF, BTC, and GlcNAc resulted in approximately 36-, 17-, and 33-fold increases in spirochete accumulation, respectively, relative to buffer alone. Statistical significance was determined using a Kruskal-Wallis test with Dunn’s multiple comparisons test against the buffer control. Bars represent mean ± SD, with individual points representing biological replicates (n = 3-5 per condition). *p < 0.05, **p < 0.01, ***p < 0.001; all others, not examined or not significant.

The preferential polar localization of both EGF and BTC, combined with the observed reciprocal competition, is consistent with both ligands recognizing a shared binding site enriched at the spirochete poles. In *B. burgdorferi*, polar localization of proteins is often associated with cell division, chemotaxis, and motility [41]. Therefore, we next asked whether EGF and BTC could function as chemoattractants for *B. burgdorferi*. To test this, we performed capillary chemotaxis assays following an established protocol [42], in which spirochetes were allowed to migrate into capillary tubes containing test proteins or controls. N-acetylglucosamine (GlcNAc) served as a positive control, as it is an established chemoattractant for *B. burgdorferi* and a key carbon source utilized during mammalian infection [14]. Human IgG isotype control served as a negative control to assess whether chemotactic responses were ligand-specific rather than driven by nonspecific attraction to proteins. As expected, GlcNAc elicited a robust chemotactic response, with approximately 33-fold more spirochetes accumulating in GlcNAc-containing capillary tubes compared with tubes containing motility buffer alone (mean 4.5 × 10^6^ cells/mL vs. 1.4 × 10^5^ cells/mL; *p* = 0.0014; Kruskal-Wallis with Dunn’s post hoc; Fig. 3D), well above the 2-fold threshold established for positive chemotactic responses [42]. The IgG isotype control did not elicit a significant chemotactic response compared with buffer alone (mean 2.8 × 10^5^ cells/mL; *p* > 0.9999; Fig. 3D). Interestingly, we observed approximately 36- and 17-fold increases in spirochete concentrations in capillary tubes containing EGF or BTC, respectively, compared with buffer alone (EGF: mean 5.0 × 10^6^ cells/mL, *p* = 0.0008; BTC: mean 2.4 × 10^6^ cells/mL, *p* = 0.0141; Fig. 3D), indicating that EGF and BTC serve as chemoattractants for *B. burgdorferi*. The magnitude of these chemotactic responses was comparable to that elicited by GlcNAc.

Together, these findings suggest that EGF and BTC recognize a shared binding site preferentially localized to the spirochete poles and function as potent host-derived chemoattractant environmental stimuli.

### Fc-tagged EGF and BTC mediate complement-dependent killing of *B. burgdorferi*

Having established that EGF and BTC bind to a site exposed on whole *B. burgdorferi*, we next investigated whether Fc-tagged proteins could opsonize the spirochete and enhance immune-mediated clearance. We hypothesized that surface-bound EGF-Fc or BTC-Fc could recruit serum complement through their Fc domains and promote bacterial killing, as is seen in other systems [40].

To test this, the typically complement-resistant *B. burgdorferi* B31 [10, 43] were incubated with EGF-Fc or BTC-Fc, human IgG isotype control as a negative control, and heat-inactivated (HI) mouse antisera raised against *B. burgdorferi* as a positive control, in the presence of 20% normal human serum (NHS; contains active complement) or HI-NHS (no active complement). Survival was assessed at 0, 1, and 4 hours post treatment (hpt) by counting motile spirochetes, relative to pretreatment spirochete concentrations. As expected, the positive control anti-*B. burgdorferi* mouse antisera, which contains antibodies recognizing *B. burgdorferi*, led to significantly decreased spirochete survival in the presence of NHS at 1 and 4 hpt, compared to IgG isotype control-treated spirochetes (IgG: 105.0% at 1 hpt and 103.7% at 4 hpt survival; antisera: 42.3% at 1 hpt and 58.0% at 4 hpt; *p* = 0.0363 and 0.0316 at 1 and 4 hpt, respectively; Kruskal-Wallis with Dunn’s post hoc; Fig. 4A). Spirochete survival was no different in spirochetes treated with IgG or anti-*B. burgdorferi* antisera in the presence of HI-NHS, indicating complement-mediated killing. Similarly, spirochetes treated with EGF-Fc or BTC-Fc in the presence of NHS saw significantly decreased spirochete survival at 1 and 4 hours, compared with IgG-treated spirochetes (EGF-Fc: 43.6% survival at 1 hpt, *p* = 0.0181, and 54.0% at 4 hpt, *p* = 0.0021; BTC-Fc: 37.8% at 1 hpt, *p* = 0.0075 and 53.0% at 4 hpt, *p* = 0.0065; Fig. 4B,C), and no differences in spirochete survival were observed in the presence of HI-NHS, indicating that EGF-Fc and BTC-Fc treatment can promote complement-mediated killing of the spirochetes.

**Figure 4.**
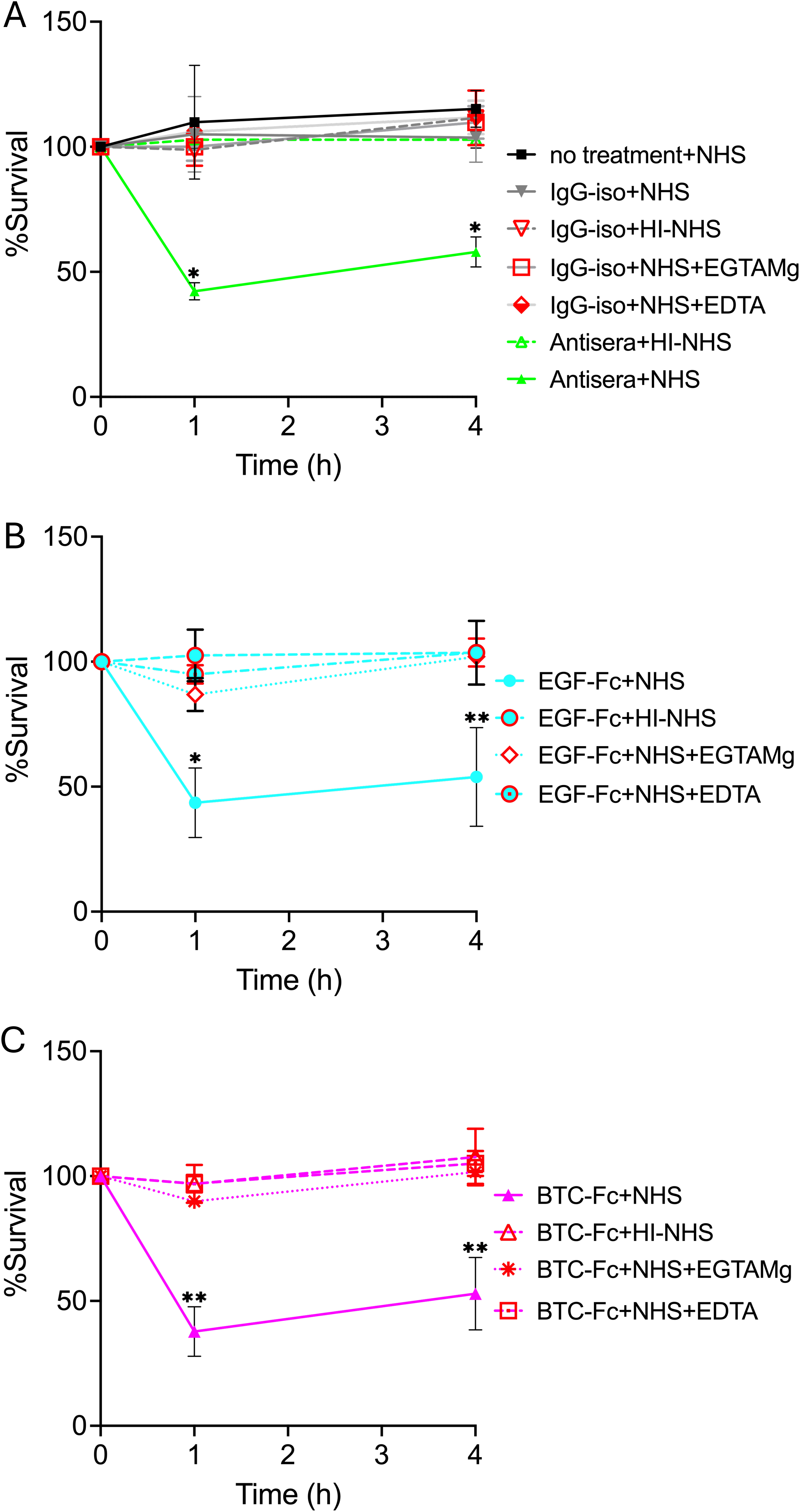
Fc-tagged EGF and BTC mediate complement-dependent killing of *B. burgdorferi*. Survival of *B. burgdorferi* B31 incubated with human IgG isotype control or anti-*B. burgdorferi* mouse antisera (**A**), EGF-Fc (**B**), or BTC-Fc (**C**) in the presence of 20% normal human serum (NHS), heat-inactivated NHS (HI-NHS), NHS supplemented with Mg-EGTA (classical and lectin pathway inhibition), or NHS supplemented with EDTA (inhibition of all complement pathways), as indicated. Untreated spirochetes incubated with NHS served as an additional control. Motile spirochetes were enumerated by dark-field microscopy at 0, 1, and 4 h post treatment and normalized to counts at 0 h. Data represent mean ± SD from six independent biological replicates. Statistical significance was determined using Kruskal-Wallis tests with Dunn’s multiple comparisons tests at individual time points. Relative to the IgG + NHS control, spirochete survival was significantly reduced following treatment with anti-*B. burgdorferi* antisera (1 h, p = 0.0363; 4 h, p = 0.0316), EGF-Fc (1 h, p = 0.0181; 4 h, p = 0.0021), or BTC-Fc (1 h, p = 0.0075; 4 h, p = 0.0065) in the presence of NHS. *p < 0.05, **p < 0.01 compared to treatment with IgG-iso+NHS. All others not significant.

As the classical pathway of complement is responsible for killing of bacteria opsonized with antibodies or Fc-tagged proteins [40], we hypothesized that the classical pathway of complement is responsible for killing here. To begin to characterize the pathway of complement responsible for killing, and to further confirm killing is complement dependent, we also performed identical killing assays using NHS treated with 10 mM EGTA, which chelates calcium to ablate the classical and lectin-based complement pathways, and 5 mM MgCl_2_ (Mg-EGTA) while preserving the alternative pathway [44]. We also performed killing assays in the presence of EDTA, which chelates both magnesium and calcium, thereby blocking all complement cascade pathways [44]. Doing so ablated killing to levels indistinguishable from IgG or HI-NHS negative controls (Fig 4A-C), supporting that observed killing in the presence of EGF-Fc or BTC-Fc is due to complement activation, likely of the classical pathway.

### Fc-tagged EGF and BTC enhance opsonophagocytosis of *B. burgdorferi*

In addition to complement-mediated killing, Fc domains can engage Fcγ receptors on phagocytic cells to promote killing via opsonophagocytosis [39]. We therefore investigated whether Fc-tagged EGF or BTC could enhance such macrophage uptake of *B. burgdorferi*, using both human THP-1 monocyte-derived differentiated macrophages and murine bone marrow-derived macrophages (BMDM), using a modified assay used to quantify the phagocytosis of apoptotic cells by co-labeling targets with CellTrace Yellow (CTY) and CypHer5E [45].

As above, *B. burgdorferi* B31 were preincubated with EGF-Fc, BTC-Fc, heat-inactivated anti-*Borrelia* antisera as a positive control source of opsonizing anti-*Borrelia* antibody, or human IgG-isotype control as a negative control. These spirochetes were also labeled with CTY to identify bacteria associated with phagocytes, and with the pH-sensitive dye CypHer5E to detect bacteria delivered to acidic phagolysosomal compartments. These spirochetes were then incubated together with BMDM at a multiplicity of infection (MOI) of 1 for 1 hour, or with THP-1 at an MOI of 5 for 1.5 hours. Macrophage fluorescence indicative of spirochete colocalization and phagocytosis was determined by flow cytometry. Compared to the IgG-treated negative controls, both EGF-Fc and BTC-Fc-treated spirochetes saw significantly more association with THP-1 cells as indicated by % CTY-positive cells, no different than the anti-*B. burgdorferi* antisera-treated positive control spirochetes (IgG: 2.27% THP-1 CTY+; EGF-Fc: 19.68%, *p* = 0.0416; BTC-Fc: 19.83%, *p* = 0.0416; antisera: 17.87%; Kruskal-Wallis with Dunn’s post hoc; Fig. 5A), indicating that EGF- and BTC-Fc can lead to greater macrophage association.

**Figure 5.**
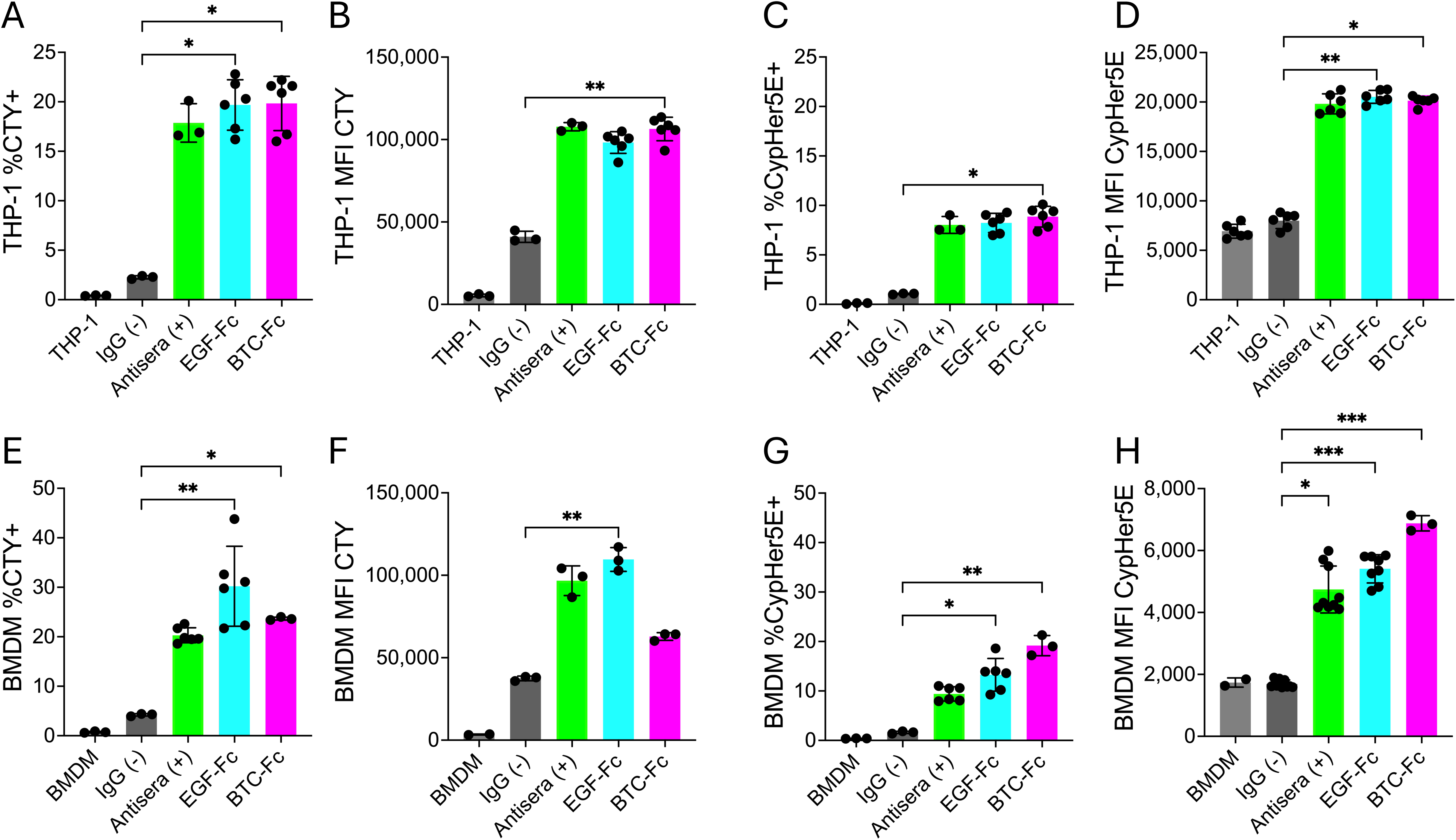
Fc-tagged EGF and BTC enhance opsonophagocytosis of *B. burgdorferi*. Spirochetes dual-labeled with CellTrace Yellow (CTY) and CypHer5E were opsonized with EGF-Fc, BTC-Fc, human IgG isotype control (negative control), or heat-inactivated anti-*B. burgdorferi* mouse antisera collected at 120 days post infection (positive control). Spirochetes were incubated with human THP-1 monocyte-derived macrophages (A-D; MOI 5, 1.5 h) or murine bone marrow-derived macrophages (E-H; MOI 1, 1 h). Uninfected macrophages served as baseline controls. Cell association was assessed by quantification of the percentage of CTY-positive macrophages (**A, E**) and CTY fluorescence intensity (**B, F**). Delivery of spirochetes to acidic phagolysosomal compartments was assessed by quantification of the percentage of CypHer5E-positive macrophages (**C, G**) and CypHer5E fluorescence intensity (**D, H**). Bars represent mean ± SD, with individual points representing biological replicates. Each readout was analyzed independently using a Kruskal-Wallis test with Dunn’s multiple comparisons test. Asterisks denote comparisons against the human IgG isotype control. *p < 0.05, **p < 0.01, ***p < 0.001; all others, not examined or not significant.

Similarly, THP-1 cells incubated with BTC-Fc-treated spirochetes had significantly higher CTY MFI than IgG-treated spirochetes (IgG: Mean CTY MFI 41,026, BTC-Fc: 106,451, *p* = 0.0054; Fig. 5B). CTY MFI of THP-1 cells incubated with EGF-Fc (Mean MFI 98,202) was not significantly different from those incubated with IgG, BTC-Fc, or antisera-treated spirochetes (Fig. 5B). The proportion of THP-1 cells positive for CypHer5E was significantly greater for those incubated with BTC-Fc, indicative of increased phagocytosis of stained *B. burgdorferi*. The proportion of CypHer5E-positive THP-1 cells incubated with EGF-Fc was no different than those incubated with IgG, antisera, or BTC-Fc-treated spirochetes (IgG: 1.06%; BTC-Fc: 8.86%, *p* = 0.0143; EGF-Fc: 8.23%; antisera: 8.03%; Fig. 5C). CypHer5E fluorescence intensity was significantly greater for THP-1 cells incubated with either BTC-Fc or EGF-Fc-treated spirochetes compared with IgG (IgG: CypHer5E MFI 7,993; BTC-Fc: 20,126, *p* = 0.0112; EGF-Fc: 20,517, p = 0.0011; Fig. 5D).

Similar trends were seen with BMDMs. A significantly higher proportion of BMDMs incubated with EGF-Fc or BTC-Fc-treated spirochetes was CTY positive compared to those incubated with negative control IgG-treated spirochetes (IgG: 4.22% CTY+; EGF-Fc: 30.22%, *p* = 0.0054; BTC-Fc: 23.67%, *p* = 0.0463; Fig. 5E) and CypHer5E positive (IgG: 1.63% CypHer5E+; EGF-Fc: 13.26%, *p* = 0.0418; BTC-Fc: 19.17%, *p* = 0.0031; Fig. 5G), indicative of both increased cell association and opsonophagocytosis. CTY fluorescence intensity was significantly greater in BMDMs incubated with EGF-Fc-treated spirochetes compared with IgG-treated spirochetes (Mean CTY MFI IgG: 37,449; EGF-Fc: 109,613, *p* = 0.0097; Fig. 5F), but BTC-Fc was not significantly different (Mean MFI BTC-Fc: 62,881, *p* = 0.9245). CypHer5E intensity was significantly higher for BMDMs incubated with either EGF-Fc or BTC-Fc-treated spirochetes compared with IgG (Mean CypHer5E MFI IgG: 1,691; EGF-Fc: 5,409, *p* = 0.0006; BTC-Fc: 6,879, *p* = 0.0002; Fig. 5H), indicative of increased opsonophagocytosis. Overall, our findings with opsonophagocytosis and complement-mediated killing provide indirect confirmation of EGF and BTC binding to *B. burgdorferi*. Although these experiments were performed in vitro, they indicate that these interactions can be targeted to stimulate immune clearance.

## DISCUSSION

Host-pathogen protein-protein interactions are critical to the ability of *B. burgdorferi* to colonize host tissues, evade the host immune response, and survive within the mammalian host [3]. The identification and characterization of these interactions is therefore important not only for identifying targets for the development of improved therapeutics and preventatives for Lyme disease, but also for uncovering the basic biology of how these divergent bacteria survive the host environment. Here, we describe the binding of two EGF-family proteins, EGF and BTC, to the surface of *B. burgdorferi* and demonstrate that both proteins acted as chemoattractants for the spirochetes. Further, we demonstrate that these interactions can be exploited to promote both complement-mediated killing and opsonophagocytosis of *B. burgdorferi*, establishing the potential therapeutic vulnerability of these interactions.

The recognition of EGF-family proteins is a previously uncharacterized class of host-pathogen interactions for *B. burgdorferi*, though is seen in other pathogens. In the mammalian host, EGF-family proteins play important roles in a number of biological processes, including cell proliferation, differentiation, and tissue repair, through their interactions with members of the EGF receptor (EGFR) family [30]. *Neisseria gonorrhoeae* induces the activation of EGFR to disrupt epithelial cell junctions, facilitating the movement of the bacteria across epithelial barriers [46]. EGF itself binds to the bacteria *M. tuberculosis* and *M. avium*, and the parasite *S. mansoni*, stimulating bacterial growth and parasite protein and DNA synthesis [33, 34]. Our findings that EGF and BTC bound to *B. burgdorferi* suggest this class of host-pathogen interactions is more widespread than previously appreciated. EGF and BTC bound *B. burgdorferi* at comparable levels, and competitive binding assays suggest that they recognize an overlapping binding site on the spirochete surface, which is further supported by the asymmetrical competition we observed. The approximately 36 kDa BTC-Fc (BTC: 10 kDa; Fc: 26 kDa) is substantially larger than the approximately 6 kDa untagged EGF, and the Fc domain forms a dimer [47]. This would further increase the size and avidity of BTC-Fc [47], enhancing its ability to block binding of uEGF, as we observed. Regardless, BTC contains an EGF-like domain [30], so it stands to reason that EGF and the EGF-like domain of BTC are recognized by the same *B. burgdorferi* binding partner, and our proteinase K experiments indicated this binding partner is a surface protein. EGF-like domains are common structural motifs found in a number of mammalian proteins [30, 48], raising the possibility that a broader repertoire of host proteins may be recognized by the spirochetes, or by other EGF-binding pathogens. Future studies examining additional EGF-like domain-containing proteins will help to define the breadth and specificity of these interactions.

Our findings here also provide insight into the identity of the *B. burgdorferi* receptor of EGF and BTC. The spirochete encodes over 120 lipoproteins, 86 of which have been shown to localize to the spirochete surface, and a number of other outer membrane proteins [13, 49]. Many of these have known or predicted protein-binding properties [3, 13], though none share obvious sequence homology with known EGF receptors, making it difficult to identify receptor candidates. Our previous work found treatment with EGF induced changes to *B. burgdorferi* gene expression [28], and here we found EGF and BTC acted as potent chemoattractants. As such, it stands to reason that recognition is mediated by a transmembrane protein, or a protein otherwise poised to recognize an extracellular cue and convey that signal to induce an intracellular change. Providing further insight into the identity of this receptor, we have also found both proteins preferentially bound to the poles of the spirochetes where a number of proteins involved in *B. burgdorferi* motility reside, including flagellar motors and chemoreceptors like methyl-accepting chemotaxis proteins [41]. Given our chemotaxis findings and the preferential polar localization of EGF and BTC, such chemoreceptors are compelling candidates for mediating the responses to these proteins, either through direct recognition or through interactions with other proteins responsible for their binding at the spirochete surface. The identification of the spirochete receptor of EGF and BTC is critical for determining the mechanisms underlying the recognition of these proteins and how this recognition gives rise to such chemotactic responses.

While our chemotaxis work highlights some potential functional significance of these interactions, an important question that remains is whether recognition of EGF and BTC matters for *in vivo* infection. EGF-family proteins can be expressed by keratinocytes in the skin in response to cutaneous injury, where they are involved in tissue repair [50, 51]. *B. burgdorferi* are introduced into the skin of the mammalian host through a tick bite, and a tick bite causes a cutaneous injury with the tick’s serrated mouth parts [52–54]. As such, the invading spirochetes likely encounter EGF and BTC induced in response to that cutaneous damage, potentially providing environmental cues encountered upon transmission and throughout infection. However, the availability and concentrations of EGF and BTC at the tick bite site, and whether these concentrations are sufficient to elicit the responses in *B. burgdorferi* observed here, remain to be determined. Examining the importance of these interactions during infection is further complicated by the apparent redundancy of EGF and BTC, in that they were both recognized by an overlapping binding site and acted as chemoattractants. As such, any biological significance of the EGF interaction examined with available EGF-deficient mouse models could be obscured by the availability and functional redundancy of BTC. Even a doubly EGF- and BTC-deficient mouse model may be insufficient, as other EGF-like domain-containing proteins may be similarly recognized and have similar effects. Rather than identifying all relevant EGF-like domain-containing proteins and developing a totally deficient mouse model, which is not feasible, future efforts should instead focus on identifying the spirochete receptor/s of these proteins and generating *B. burgdorferi* knockout mutants to be used to examine the importance of these interactions for infection and Lyme disease pathogenesis.

In addition to examining the binding of EGF and BTC to *B. burgdorferi*, we also explored whether these interactions could be exploited to promote immune-mediated clearance of the spirochetes. Fc-tagged EGF and BTC promoted complement-mediated killing of *B. burgdorferi*, likely through the classical complement pathway, and enhanced the uptake of spirochetes by both human and murine phagocytes. These findings (1) indirectly support that these proteins bind to the spirochete surface, as the Fc tags must be associated with *B. burgdorferi* and accessible to complement or Fcγ receptors to trigger the killing or phagocytosis observed, and (2) demonstrate that these interactions can be leveraged to stimulate borreliacidal activity. While the work described here was performed *in vitro*, similar studies using Fc chimeras of FH, a host complement regulatory protein that binds to the surface of *B. burgdorferi*, have demonstrated the efficacy of such an approach in preventing infection of mice with *B. burgdorferi* [40] and other pathogens [39, 55, 56], supporting the feasibility of this therapeutic modality. Our findings here demonstrate that this approach can be applied to host proteins beyond those involved with complement evasion, in this case EGF and BTC.

This potential to harness these interactions is particularly interesting, given the chemoattractant properties of EGF and BTC, and the importance of chemotaxis to *B. burgdorferi* infection and pathogenesis. Spirochetes with disrupted chemotaxis, for example those deficient in chemotaxis-associated proteins CheA2 and CheY3, become unable to disseminate, and are rapidly cleared by the immune system [12, 57]. As such, our EGF- and BTC-Fc constructs may be a powerful, multipronged targeting approach, both enhancing immune-mediated clearance, and disrupting the ability of *B. burgdorferi* to respond to host-derived chemoattractants, further impeding their infection and pathogenesis. Given the potential, future work should also examine the efficacy of these therapeutics in vivo. However, while our findings demonstrate that EGF and BTC binding can be targeted to promote spirochete clearance, it is likely that the EGF- and BTC-Fc constructs used here are likely not optimal for therapeutic development in its current form. The native EGF and BTC sequences used here retain the ability to bind to their mammalian EGFR family receptors. Therefore, they may inadvertently promote targeting and damage of host cells displaying these receptors and otherwise disrupt EGFR-mediated signaling. Further, endogenous EGF-family proteins may compete with exogenous EGF-Fc and BTC-Fc for binding to the spirochetes, potentially reducing their efficacy, especially should EGF-Fc or BTC-Fc have short half-lives. Future work should therefore focus on developing stable ligand constructs that recognize the *B. burgdorferi* receptor with high affinity, but not mammalian receptors. High-throughput approaches incorporating both positive selection for spirochete binding and negative selection against mammalian receptor engagement would accelerate the identification of such candidates. Identification and structural characterization of the spirochete receptor would greatly facilitate the development of such a construct.

Beyond the therapeutic implications of these interactions, our findings raise broader questions regarding the repertoire of host-derived environmental stimuli recognized by *B. burgdorferi*. Our findings here that EGF and BTC influence *B. burgdorferi* chemotaxis, combined with our previous findings that EGF influences the expression of genes required for mammalian infection [28], indicate that host signaling proteins can serve as environmental cues for the spirochetes. Further characterization of the repertoire of host proteins recognized by *B. burgdorferi*, and the mechanisms underlying their recognition, may uncover previously unrecognized mechanisms by which the spirochetes sense and respond to their environment. Overall, our findings here identify a previously uncharacterized class of host-pathogen interactions through which *B. burgdorferi* senses and responds to its host environment. Further exploration of these host-pathogen interactions may provide insight into the diverse mechanisms by which bacteria sense and adapt to the host environment, while revealing previously unappreciated opportunities for therapeutic intervention.

## AUTHOR CONTRIBUTIONS

M.K.N.: Conceptualization, Formal analysis, Investigation, Data curation, Writing - original draft, Visualization

S.H.: Investigation and Formal Analysis of opsonophagocytosis and flow cytometry data

K.N.: Methodology and Resources for opsonophagocytosis assays

J.M.: Investigation and Formal Analysis of flow cytometry data

E.E.J.: Investigation and Analysis of BTC and EGF binding

E.F.: Resources for the Investigation and Analysis of BTC and EGF binding

T.J.O.: Methodology and Resources for opsonophagocytosis assays

A.J.O.: Methodology and Resources for opsonophagocytosis assays and flow cytometry

T.M.H.: Conceptualization, Formal Analysis, Investigation, Data curation, Writing - original draft, Visualization, Supervision, Project administration, Funding acquisition

All authors: Writing - review and editing

## ACKNOWLEDGEMENTS

The authors would like to thank Heather Kulaga and Nicole Baumgarth (Johns Hopkins University) for providing reagent support for complement killing assay, Sachie Kanatani and Photini Sinnis (Johns Hopkins University) for fluorescence microscopy support, Arturo Casadevall and J. Alberto Patiño-Medina (Johns Hopkins University) for advice on opsonophagocytosis assays; Sean Prigge and Rubayet Elahi (Johns Hopkins University) for reagent support. We thank Erin Goley (Johns Hopkins University), Justin Radolf and Melissa Caimano (University of Connecticut), and Aaron Ring (Fred Hutchinson Cancer Center) for helpful discussions about this project. This work was supported by the NIH-NIAID K22 Career Transition Award (K22AI184753), The Sherrilyn and Ken Fisher Center for Environmental Infectious Diseases Discovery Award, and startup funds through the Lyme and Tickborne Diseases Research and Education Institute in the Department of Molecular Microbiology and Immunology at the Johns Hopkins Bloomberg School of Public Health.

## MATERIALS AND METHODS

### Bacterial Strains and Culture

*Borrelia burgdorferi* B31 (NCBI: txid224326) and GFP-tagged *B. burgdorferi* B31-A3 [58] were grown at 33°C in Barbour-Stoenner-Kelly H (BSK-H) complete medium with 6% rabbit serum (Thermo Fisher; 16120107). *Borrelia* were grown to mid-log growth phase, approximately 2 × 10^7^ to 5 × 10^7^ cells/mL before performing binding assays. Spirochetes were counted using a Petroff-Hausser counting chamber under a dark-field microscope.

### Flow Cytometry Binding Assays

For all flow cytometry-based binding assays, mid-log phase *B. burgdorferi* B31 (5 × 10^7^ cells per condition) were pelleted by centrifugation at 3,800 x g for 10 min and resuspended in the appropriate treatment condition. For direct binding assays (Fig. 1A), spirochetes were incubated with 1 µg recombinant human EGF, BTC, or PBS as a negative control for 1 h at 33°C. Following incubation, cells were washed with PBE buffer (PBS supplemented with 1% BSA and 5mM EDTA), then incubated with rabbit anti-human EGF or anti-human BTC antibody (1:400) for 1 h at room temperature. After washing with PBE, cells were incubated with PE-conjugated donkey anti-rabbit IgG secondary antibody (1:1000) for 1 h at room temperature. Cells were washed a final time with PBE, resuspended, and analyzed on a CytoFLEX S flow cytometer (Beckman Coulter). Spirochetes were gated by forward and side scatter (FSC/SSC), and 10,000-30,000 events were collected per sample. Fluorescence intensity was quantified as the geometric mean fluorescence intensity (MFI). All experiments were performed with a minimum of three biological replicates.

For competitive inhibition assays, the same general protocol was followed with the following modifications. To assess competition of BTC-Fc binding by unlabeled EGF (Fig. 1B), spirochetes were preincubated with 17-fold or 25-fold excess untagged EGF (uEGF) for 1 h at 33°C. Without washing, 1 µg BTC-Fc was then added directly to the same tube and incubated for an additional 1 h at 33°C. Binding was detected using an anti-Fc secondary antibody. To assess reciprocal competition of uEGF binding by BTC-Fc (Fig. 1C), spirochetes were preincubated with 1-fold or 5-fold excess BTC-Fc for 1 h at 33°C, followed by direct addition of uEGF without washing and incubation for an additional 1 h at 33°C. Binding was detected using rabbit anti-EGF antibody (1:400) followed by PE-conjugated donkey anti-rabbit IgG secondary antibody (1:1000). In both competition formats, a no-competitor control (PBS pre-incubation) was processed through the same pre-incubation step to serve as the baseline for comparison. All subsequent wash, staining, and acquisition steps were performed as described above.

### Proteinase K Treatment

Surface accessibility of the EGF/BTC binding site was assessed by proteinase K (PK) treatment of intact spirochetes prior to ligand binding, following established protocols with minor modifications [49]. Mid-log phase *B. burgdorferi* B31 were harvested by centrifugation at 3,000 x g at room temperature and washed once by resuspension in sterile Dulbecco’s phosphate-buffered saline supplemented with 5 mM MgCl₂ (dPBS+Mg). Cells were then resuspended in dPBS+Mg containing 200 µg/mL proteinase K (Takara) or an equivalent volume of dH₂O (mock-treated control) and incubated for 1 h at room temperature. Reactions were terminated by addition of PMSF to a final concentration of 5 mM. Mock-treated samples received equivalent PMSF treatment. Cells were then washed once with dPBS+Mg to remove residual protease and PMSF, and subsequently incubated with 1 µg EGF, BTC, or PBS as a negative control, followed by antibody staining and flow cytometric analysis as described above.

### Immunofluorescence Microscopy

For immunofluorescence microscopy, mid-log phase GFP-expressing *B. burgdorferi* B31 (5 × 10^7^ cells per condition) were incubated with 1 µg recombinant human EGF, BTC, or PBS as a negative control for 1 h at 33°C, followed by staining with rabbit anti-human EGF or anti-human BTC antibody (1:400) and PE-conjugated donkey anti-rabbit IgG secondary antibody (1:1000) for 1 h each at room temperature, as described above for flow cytometry. Spirochetes were counterstained with Hoechst 33342 (5 µM final concentration; prepared from a 1 mM intermediate stock diluted 1:200 into the bacterial suspension) to visualize DNA. Stained, unfixed spirochetes were mounted on glass slides with ProLong Gold antifade mounting medium (Invitrogen), sealed with coverslips (Corning), and imaged on a Nikon Eclipse E600 widefield fluorescence microscope equipped with a 40x oil immersion objective. Images were acquired in three channels: Hoechst (DNA), GFP (*B. burgdorferi*), and PE (ligand binding). Post-acquisition image processing was performed in FIJI (ImageJ).

#### Corrected Total Cell Fluorescence (CTCF)

To quantify ligand binding intensity (Fig. 2B), corrected total cell fluorescence (CTCF) was measured from the PE channel using a semi-automated macro in FIJI. For each image, 3-4 cell-free background regions of interest (ROIs) were manually selected to determine mean background fluorescence, followed by manual selection of individual spirochete ROIs. CTCF was calculated for each cell as CTCF = Integrated Density - (Area x Mean Background Fluorescence) where Integrated Density and Area were measured from the cell ROI and Mean Background Fluorescence was the average mean intensity across background ROIs for that image. CTCF values were computed in R (v4.2.2) and exported for statistical analysis. A total of n = 37 (EGF) and n = 35 (BTC) spirochetes were quantified across experiments.

#### Binding Pattern Classification

To characterize the spatial distribution of ligand binding (Fig. 3), individual spirochetes were scored by a single blinded observer for signal localization in the PE channel. Spirochetes were classified into four categories based on the position of fluorescence signal: one pole, two poles, middle (mid-cell region), or pole+middle (signal present at both polar and mid-cell positions). Classification was guided by line-profile analysis of fluorescence intensity along the longitudinal axis of each spirochete, generated in FIJI from the PE channel (Fig. 3A,B). Fluorescence intensity peaks corresponding to the cell termini indicated polar localization, while peaks at the cell midpoint indicated mid-cell localization. A total of n = 15 (EGF) and n = 21 (BTC) spirochetes were scored.

### Chemotaxis Assay

Chemotactic responses of *B. burgdorferi* to EGF and BTC were assessed using a capillary tube chemotaxis assay, similar to previously described [14, 42]. A 2% methylcellulose stock solution was prepared by adding 2 g methylcellulose powder to 70 mL hot water, stirring for 1 h, then adding 30 mL cold water and stirring overnight at 4°C until fully dissolved and viscous. Motility buffer (1x) contained 50 mM HEPES (pH 7.6), 75 mM NaCl, 0.4 mM MgCl₂, and 0.05 mM Na₂EDTA·2H₂O in high-purity water.

For spirochete preparation, mid-log phase *B. burgdorferi* B31 (7 × 10^7^ cells) were pelleted at 1,800 x g for 15 min at room temperature. The pellet was resuspended in 2.5 mL 1x motility buffer, then mixed gently with 2.5 mL 2% methylcellulose stock to yield a final suspension in 1% methylcellulose. Flagellar motility was verified by dark-field microscopy prior to use.

Chemoattractant solutions were prepared in 1x motility buffer with 1% methylcellulose to match the viscosity of the bacterial suspension. Test conditions included 1 µg recombinant human EGF, 1 µg recombinant human BTC, 1 µg human IgG (negative control), 100 mM N-acetylglucosamine (GlcNAc; positive control), or motility buffer alone (buffer negative control). Glass capillary tubes (75 mm; Reallnaive) were loaded by capillary action with approximately 40 µL of each chemoattractant solution, and the dry end was immediately sealed with parafilm. The exterior of each tube was wiped clean with lint-free tissue. The open end of each loaded capillary was then suspended vertically into 150 µL of the processed spirochete suspension in a V-bottom 96-well plate, submerged approximately 5-10 mm into the bacterial suspension without contacting the plate bottom. The assembled plate was incubated undisturbed for 2 h at 32°C in a humidified incubator.

Following incubation, capillary tubes were carefully extracted and the exterior walls wiped thoroughly with fresh lint-free tissue to remove adherent bacteria. The sealed end was removed and the capillary contents (∼40 µL) were expelled into 360 µL of 1x motility buffer (1:10 dilution) to break the methylcellulose viscosity. Spirochete concentrations were determined by dark-field microscopy using a Petroff-Hausser counting chamber. All conditions were performed with 3-5 biological replicates.

### Complement Killing Assay

Complement-mediated killing of *B. burgdorferi* was assessed by serum bactericidal assay, following established protocols with minor modifications [38, 40]. Mid-log phase *B. burgdorferi* B31 were harvested by centrifugation at 3,800 x g for 10 min at room temperature, washed once with Ca²⁺/Mg²⁺-free PBS (dPBS), and resuspended in dPBS containing 1 µg of EGF-Fc, BTC-Fc, human IgG isotype control, or heat-inactivated anti-*B. burgdorferi* mouse antisera (HI-α-Bb ms). The anti-*B. burgdorferi* antisera were generated by needle inoculation of C57BL/6 mice with *B. burgdorferi* N40 and collected at 120 days post-infection; antisera were heat-inactivated at 56°C for 30 min prior to use and added undiluted. Spirochetes were preincubated with the respective opsonins for 30 min at 33°C to allow surface binding, then washed twice with PBS⁻ at 3,800 x g for 10 min to remove unbound protein, and resuspended in PBS⁻ supplemented with 0.1% gelatin to a final concentration of 1 × 10^7^ cells/mL.

Bactericidal reactions were assembled in triplicate in sterile 96-well plates at a final volume of 100 µL per well, containing 50 µL of opsonized spirochetes (5 × 10^5^ cells) and 20 µL of normal human serum (NHS; Thermo Fisher Scientific, Cat #31876) as a source of active complement (20% final concentration). To characterize the pathway of complement activation, parallel wells received NHS supplemented with 10 mM EGTA and 5 mM MgCl₂ (Mg-EGTA) to selectively block the classical and lectin pathways while preserving the alternative pathway, or 10 mM EDTA to block all complement pathways [44]. Chelator stocks were prepared as 10x concentrates, filter-sterilized, and added at 10 µL per well. Additional controls included heat-inactivated NHS (HI-NHS; 56°C, 30 min) to confirm complement dependence, and a buffer-only baseline (no serum). The remaining volume in each well was brought to 100 µL with 0.1% gelatin-dPBS buffer.

Plates were incubated at 33°C and spirochete viability was assessed at 0, 1, and 4 h by dark-field microscopy. At each time point, an aliquot from each well was loaded onto a Petroff-Hausser counting chamber and motile spirochetes were enumerated from randomly selected fields. Non-motile spirochetes exhibiting loss of membrane integrity or overt lysis were scored as dead. Percent survival was calculated relative to the 0 h count for each individual condition.

### Opsonophagocytosis Assay

The ability of Fc-tagged EGF and BTC to promote phagocytic uptake of *B. burgdorferi* was assessed using human THP-1 monocyte-derived macrophages and murine bone marrow-derived macrophages (BMDMs).

THP-1 Differentiation.

THP-1 human monocytic cells (ATCC, TIB-202) were maintained in RPMI-1640 (ATCC Modified) supplemented with 10% heat-inactivated FBS. For differentiation into macrophage-like cells, THP-1 monocytes were seeded in 24-well plates and treated with 5 ng/mL phorbol 12-myristate 13-acetate (PMA) for 24 h, followed by a 48 h rest period in PMA-free complete medium prior to use in phagocytosis assays.

#### BMDM Differentiation

Bone marrow-derived macrophages (BMDMs) were generated from 7 to 10 week old male and female C3H/HeJ mice. Bone marrow cells were collected by flushing femurs and tibias with 10 mL sterile MACS buffer (PBS + 0.5% bovine serum albumin + 2 mM EDTA) using a syringe and a 25G needle, and were dissociated by gently flushing through a 70 μm filter with the back of the syringe plunger. Bone marrow suspensions were spun down and lysed with 1 mL ACK lysing buffer (Gibco, A10492-01) for 5 min, washed with 10 mL PBS, and centrifuged at 1500 rpm for 5 min at 4°C. Cells were then resuspended, counted, and plated at 3 × 10^6^ cells per 10 cm non-tissue culture-treated petri dish in 10 mL complete α-MEM (α-MEM supplemented with 10% heat-inactivated FBS, 1% penicillin-streptomycin, and 1 mM L-glutamine) containing 50 ng/mL recombinant M-CSF. Macrophages were differentiated for at least 7 days, with half of the medium replaced with fresh M-CSF-containing medium every 3 to 4 days. The day before the assay, BMDMs were washed once with PBS, detached with trypsin for 5 min, collected in 10 mL antibiotic-free complete α-MEM, centrifuged, washed, and counted. Cells were seeded into 24-well plates at 2 × 10^5^ cells per well in 500 μL antibiotic-free complete α-MEM containing 50 ng/mL M-CSF.

#### Bacterial Labeling

Mid-log phase *B. burgdorferi* B31 were harvested by centrifugation at 3,800 x g for 15 min and washed once with HBSS. Spirochetes were then resuspended in HBSS containing 5 µM CellTrace Yellow (CTY; Invitrogen, Cat #C34573) to label total macrophage-associated bacteria and CypHer5E NHS ester (1:10,000; Cytiva, Cat #PA15401) to detect bacteria delivered to acidic phagolysosomal compartments. CypHer5E is a pH-sensitive dye that is minimally fluorescent at neutral pH but becomes brightly fluorescent upon acidification within phagolysosomes, thereby distinguishing internalized bacteria from those merely surface-associated. Spirochetes were incubated in the staining cocktail for 30 min at 33°C in the dark with gentle swirling every 10 min. The labeling reaction was quenched by addition of HBSS supplemented with 10% FBS, and spirochetes were pelleted and washed with HBSS to remove excess dye.

#### Opsonization

Labeled spirochetes were resuspended in PBS containing 1 µg of EGF-Fc, BTC-Fc, human IgG isotype control, or heat-inactivated anti-*B. burgdorferi* mouse antisera (HI-α-Bb ms D120; undiluted) and preincubated for 30 min at 33°C. Spirochetes were then washed twice with PBS⁻ at 3,800 x g for 10 min to remove unbound opsonin.

#### Phagocytosis Assay

Opsonized, dual-labeled spirochetes were added to macrophage monolayers (with no serum present to remove confounding effects of complement-mediated phagocytosis) at a multiplicity of infection (MOI) of 5 for THP-1 or 1 for BMDMs in 24-well plates. Co-cultures were incubated at 37°C with 5% CO₂ for 1.5 h (THP-1) or 1 h (BMDMs). Following incubation, wells were washed to remove non-associated extracellular bacteria. THP-1 macrophages were detached using Accutase, and BMDMs were detached by gentle scraping. Cells were resuspended and analyzed on a CytoFLEX S flow cytometer (Beckman Coulter). Macrophages were gated by forward and side scatter (FSC/SSC). The percentage of CTY⁺ macrophages (indicating spirochete association) and CypHer5E⁺ macrophages (indicating phagolysosomal delivery) were determined using thresholds set by positive and negative control populations. Geometric mean fluorescence intensity (MFI) was recorded for both channels. All experiments were performed with a minimum of three biological replicates.

### Statistical Analysis and Software

Flow cytometry samples were acquired on a CytoFLEX flow cytometer using CytExpert software (Beckman Coulter) and analyzed in FlowJo (v10; BD Biosciences), with events gated on B. burgdorferi spirochetes (FSC/SSC) or macrophages (FSC-H/SSC-H) and quantified as percentages of positive populations, mean fluorescence intensity (MFI), or histograms normalized to mode. Microscopy images were acquired using NIS-Elements software (Nikon Instruments) and processed or quantified using Fiji (ImageJ). Statistical analyses and plotting were performed in GraphPad Prism (v10; GraphPad Software). Comparisons were evaluated using the Kruskal-Wallis test with Dunn’s multiple comparisons test, Mann-Whitney test, or χ^2^ as specified in the figure legends and results. Data are presented as mean ± SD unless otherwise indicated, and p < 0.05 was considered statistically significant.

| **REAGENT or RESOURCE** | **Source** | **Identifier/Cat no./Notes** |
|---|---|---|
| **Recombinant proteins, Peptides and Antibodies** |  |  |
| EGF Fc Chimera, Human | GenScript | Z03377-10 |
| Betacellulin hFc Chimera, Human | GenScript | Z05080-100 |
| Human EGF, Animal-Free Recombinant Protein, PeproTech | Peprotech | AF-100-15 |
| Human Betacellulin Recombinant Protein, PeproTech | PeproTech | 100-50-250UG |
| Rabbit anti-human betacellulin | PeproTech | 500-P254 |
| Rabbit anti-human EGF | PeproTech | 500-P45 |
| Human IgG isotype control | Invitrogen | 02-7102 |
| Mouse Anti-human IgG1 Fc, secondary antibody, Alexa Fluor 488 | Invitrogen | A-10631 |
| F(ab')2- Donkey anti-Rabbit IgG (H+L) PE | Invitrogen | 12-4739-81 |
| **Dyes** |  |  |
| Hoechst 33342 | Thermo Fisher | H1399 |
| CellTrace Yellow | Invitrogen | C34573 |
| CypHer5E | Millipore Sigma | GEPA15401 |
| **Other Reagents** |  |  |
| GlcNAc | Sigma | A3286-5G |
| EGTA | Millipore Sigma | RES3010E-A102X |
| Proteinase K | Takara Bio | 740506 |
| MgCl<sub>2</sub> | Millipore Sigma | M8266-100G |
| EDTA | Millipore Sigma | 79884-50G |
| **Media Components** |  |  |
| CMRL1066 10X w/o L-Glutamine (Powder) | USBio | C5900-05 |
| Rabbit Serum | Thermo Fisher Scientific | 16120107 |
| HBSS | Gibco | 14170-112 |
| RPMI-1640 (ATCC modification) | Gibco | A10491-01 |
| FBS | Corning | 35-010-CV |
| **Cell Lines** |  |  |
| THP-1 | ATCC | TIB-202; Tamara O’Connor Lab |
| BMDM | C3H/HeJ mouse strain | Anya O’Neal Lab |
| **Sera** |  |  |
| Normal human serum (NHS) | Thermo Fisher Scientific | 31876 |
| Anti-*Borrelia* mouse antisera | C57BL/6J mouse strain, 120 days post infection with *B. burgdorferi* N40 strain | Nicole Baumgarth Lab |

